# Humoral response and one-year durability of RSV prefusion F vaccination in lung transplant recipients

**DOI:** 10.64898/2026.12.22.776064

**Authors:** Christopher Alexander Hinze, Ole Zelmer, Charlotte Sybrecht, Sibylle Haid, Jens Gottlieb, Thomas Pietschmann

**Affiliations:** Department of Respiratory Medicine and Infectious Diseases, Hannover Medical School, Carl-Neuberg-Straße 1, 30625 Hannover, Germany; Biomedical Research in Endstage and Obstructive Lung Disease Hannover (BREATH), Member of the German Center for Lung Research (DZL), Carl-Neuberg-Straße 1, 30625 Hannover, Germany; Institute for Experimental Virology, TWINCORE – Centre for Experimental and Clinical Infection Research, a Joint Venture between Helmholtz Centre for Infection Research and Hannover Medical School, Feodor-Lynen-Straße 7, 30625 Hannover, Germany; German Center for Infection Research (DZIF), Partner Site Hannover-Braunschweig, Feodor-Lynen-Straße 7, 30625 Hannover, Germany; Cluster of Excellence RESIST (EXC 2155), Hannover Medical School, Carl-Neuberg-Straße 1, 30625 Hannover, Germany

**Keywords:** Respiratory syncytial virus, Lung transplantation, Neutralizing antibodies, Prefusion F vaccine, Vaccine immunogenicity, Immunocompromised host

## Abstract

Respiratory syncytial virus (RSV) causes substantial morbidity in lung transplant recipients, yet immunogenicity data from large real-world cohorts for the licensed prefusion F vaccines in this population are limited. In this single-center cohort study, 79 adult lung transplant recipients who received either the adjuvanted RSVPreF3-AS01E or the bivalent RSVpreF vaccine were included. Post-vaccination samples were obtained at 1, 6, and 12 months. Neutralizing titers against RSV-A and RSV-B were determined by a flow cytometry–based neutralization assay and expressed as fold change relative to the pre-vaccination sample and relative to the BEI Resources high-titer reference serum. Seroconversion was defined as a ≥4-fold rise. Determinants of the response were assessed using linear mixed-effects models. Median age was 57.4 years and median time since transplantation 5.8 years. Seroconversion against RSV-A occurred in 46% at 1 month, 33% at 6 months, and 23% at 12 months post vaccination, with near-identical proportions for RSV-B. Before vaccination, 4–5% of recipients had titers at or above the reference serum; this rose to 46–48% at 1 month and declined to 20–23% at 12 months post vaccination. A longer time since transplantation was associated with a greater response (2.07-fold for every 10-fold increase in time interval), whereas age, renal function, mycophenolate mofetil, prior B-cell depletion and the type of vaccine used were not. Although RSV prefusion F vaccination elicits neutralizing responses in a substantial minority of lung transplant recipients, these responses wane markedly within one year, supporting the evaluation of revaccination strategies.

## Introduction

Respiratory syncytial virus (RSV) is an important cause of lower respiratory tract disease in solid organ transplant (SOT) recipients and is associated with hospitalization, acute allograft dysfunction and adverse long-term outcomes [1-3]. Lung transplant recipients (LTRs) are particularly vulnerable because the lung allograft is continuously exposed to respiratory pathogens and antiviral immunity is impaired by chronic immunosuppression. Respiratory viral infections may therefore cause direct pulmonary injury and promote inflammatory and alloimmune processes that can contribute to chronic lung allograft dysfunction (CLAD)[1, 2].

The development of vaccines targeting the prefusion conformation of the RSV fusion F protein has substantially advanced RSV prevention. Three vaccines are currently licensed for older adults. The adjuvanted RSV prefusion F protein vaccine (Arexvy, GSK) and the mRNA-based vaccine (mResvia, Moderna) each encode or contain a single prefusion F antigen derived from RSV subgroup A. The bivalent protein-based vaccine (Abrysvo, Pfizer) contains prefusion F antigens from both subgroup A and subgroup B. Their pivotal phase 3 trials demonstrated substantial efficacy against RSV-associated lower respiratory tract disease in older adults [4-6]. However, these studies largely excluded transplant recipients meaning that vaccine efficacy and immunogenicity cannot be directly extrapolated to patients receiving chronic immunosuppression.

Emerging data suggest that RSV vaccination can induce measurable humoral and cellular immune responses in SOT recipients. However, responses can be heterogeneous and may be affected by immunosuppressive therapy, time since transplantation and other patient-related factors [7-9]. Recent trials have demonstrated increased neutralizing antibody titers against both RSV-A and RSV-B in SOT recipients and identified potential benefits of a second dose. The benefits were observed in a phase 3 trial of an mRNA-based vaccine and in a phase 2b randomized trial of the AS01E-adjuvanted vaccine, both in lung and kidney transplant recipients [9, 10]. These findings confirm that functional antiviral immunity can be induced despite chronic immunosuppression, but the magnitude and breadth of neutralizing responses in LTRs remain incompletely characterized.

Importantly, functional neutralizing antibody responses may provide complementary and potentially more clinically relevant information than vaccine-induced binding antibodies alone. While measurement of RSV-specific binding antibodies does not directly assess their ability to inhibit viral infection, neutralization assays provide a functional measure of antiviral activity. This distinction is particularly relevant in immunocompromised patients, for whom antibody quantity and functional activity may be affected differently [11-13].

The neutralizing responses of lung transplant recipients have recently been monitored for 12 months following adjuvanted vaccination, but only in recipients of a single product [10, 14]. Therefore, the magnitude, breadth and durability of functional antiviral immunity in this population remain incompletely defined. In the present study, we characterize neutralizing antibody responses against both RSV-A and RSV-B in lung transplant recipients over 12 months, who received one of the two licensed protein-based prefusion F vaccines. We also identify factors associated with the response.

## Methods

### Study design and population

We conducted a single-center observational cohort study of adult lung transplant recipients who received a licensed respiratory syncytial virus (RSV) prefusion F vaccine between December 2023 and May 2025. The adjuvanted RSVPreF3-AS01E (Arexvy®, GSK) and the bivalent unadjuvanted RSVpreF (Abrysvo®, Pfizer) vaccines were used, each given as a single intramuscular dose. mRNA-based RSV vaccines were not used in routine care and were therefore not part of this cohort. Potential participants were identified from the institutional biobank as individuals who had provided a serum sample within 12 months of vaccination and had given written informed consent. Vaccination was not age-restricted, and recipients of any transplant indication were eligible.

Assignment to a vaccine product was not randomized as it reflected product availability and prescriber preference at the time of vaccination, consistent with the real-world design. All patients received maintenance immunosuppression according to institutional standard of care, comprising a calcineurin inhibitor combined with an antiproliferative agent or an mTOR inhibitor and, in nearly all patients, low-dose corticosteroids (Table 1). The study was approved by the Ethics Committee of Hannover Medical School (approval no. 11328_BO_K_2024) and conducted in accordance with the Declaration of Helsinki. All participants provided written informed consent.

**Table 1.** Baseline characteristics of the cohort. Values are median (interquartile range) or n (%).

| **Characteristic** | **Total cohort (n = 79)** |
|---|---|
| **Demographics** |  |
| Age at vaccination, years | 57.4 (51.3–63.1) |
| Female sex | 34 (43) |
| Body mass index, kg/m<sup>2</sup> | 23.1 (20.5–25.2) |
| **Transplant characteristics** |  |
| Bilateral lung transplantation | 78 (99) |
| Re-transplantation | 9 (11) |
| Time since transplantation, years<sup>a</sup> | 5.8 (2.6–11.1) |
| **Indication for transplantation** |  |
| Interstitial lung disease | 26 (33) |
| COPD / emphysema | 22 (28) |
| α1-antitrypsin deficiency | 8 (10) |
| Cystic fibrosis | 20 (25) |
| Non-CF bronchiectasis | 5 (6) |
| Sarcoidosis | 4 (5) |
| Other<sup>b</sup> | 2 (3) |
| **Immunosuppression at vaccination** |  |
| Tacrolimus | 71 (90) |
| Ciclosporin | 8 (10) |
| Mycophenolate mofetil | 61 (77) |
| Daily dose, mg | 1500 (1000–2000) |
| Everolimus | 11 (14) |
| Azathioprine | 4 (5) |
| No antimetabolite or mTOR inhibitor | 3 (4) |
| Prednisolone | 78 (99) |
| Triple immunosuppression | 75 (95) |
| Prior B-cell depleting therapy<sup>c</sup> | 10 (13) |
| **Renal function** |  |
| eGFR, mL/min/1.73 m<sup>2</sup> <sup>d</sup> | 53.9 (42.5–73.0) |
| eGFR <60 (CKD stage ≥G3) | 42 (53) |
| eGFR <30 (CKD stage ≥G4) | 9 (11) |
| **RSV history** |  |
| Documented RSV infection before vaccination<sup>e</sup> | 22 (28) |
| **Vaccine received** |  |
| RSVPreF3-AS01E (adjuvanted) | 58 (72) |
| RSVpreF (bivalent, non-adjuvanted) | 21 (28) |

<sup>a</sup> Calculated from the first transplantation.
<sup>b</sup> Eisenmenger syndrome (n = 1) and combined heart–lung and liver transplantation for restrictive cardiomyopathy (n = 1).
<sup>C</sup> All exposures were rituximab, administered a median of 7.5 years (IQR 5.0–10.0) before vaccination. No recipient had ongoing B-cell depletion at the time of vaccination.
<sup>d</sup> CKD-EPI 2021 (race-free) creatinine equation.
<sup>e</sup> Any PCR-confirmed RSV infection documented in the institutional record prior to vaccination.
Abbreviations: CKD, chronic kidney disease; eGFR, estimated glomerular filtration rate; RSV, respiratory syncytial virus.

For each participant, the pre-vaccination biobank sample served as the individual baseline and post-vaccination samples were scheduled 1, 6 and 12 months after vaccination. As eligible patients could only be enrolled after the study had begun, those vaccinated in the earliest period after licensure were first re-sampled beyond the 1-month window and therefore did not provide a 1-month post-vaccination sample. Sampling was near-complete at 6 and 12 months.

Clinical data were extracted from the electronic patient record. Breakthrough RSV infection was defined as detection of RSV by PCR from a respiratory specimen within 12 months of vaccination. De novo donor-specific antibodies were defined as the presence of donor-specific HLA antibodies that were not present prior to vaccination [15]. HLA antibody testing was performed on clinical indication and is therefore not available for all participants at all timepoints. Prior B-cell depleting therapy was defined as treatment with rituximab at any time before vaccination. No recipient had ongoing B-cell depletion at the time of vaccination.

### Antibody neutralization assay

The full protocol and detailed information about the material is provided in the Supplementary Methods. In brief, neutralizing capacity against RSV-A and RSV-B was determined using recombinant GFP-expressing RSV-A [16] and RSV-B [17] in a flow cytometry–based microneutralisation assay on HEp-2 cells. Heat-inactivated sera (56°C for 30 min) were serially diluted in medium, incubated with virus (MOI 0.5) and added to cell monolayers. The proportion of GFP-positive cells was quantified by flow cytometry after 24 hours, and the half-maximal inhibitory serum dilution (IC50) was then derived using four-parameter logistic regression and expressed as the reciprocal dilution. All samples from a given patient were assayed within the same experimental run and the BEI Resources reference sera were included in every run. Responses are reported as ratios of these IC50 values, as the fold change over the pre-vaccination sample of the same patient and as the ratio to the high-titer reference serum, which allows comparison between patients and across runs.

### Statistical analysis

Continuous variables are reported as median with interquartile range and categorical variables as counts with percentages (Table 1, Supplementary Tables S1 and S2). Estimated glomerular filtration rate was calculated using the 2021 race-free CKD-EPI creatinine equation. Time since transplantation was calculated from the date of the first transplantation.

Neutralizing antibody responses are expressed in two ways: As the fold change relative to the pre-vaccination sample (Figure 1) and as the titer relative to the BEI Resources high-titer reference serum, which was included in every assay run (Figure 2). Seroconversion was defined a priori as a ≥4-fold rise over the pre-vaccination titer, the threshold applied in several vaccine trials including RSV [9, 10, 18].

**Figure 1:**
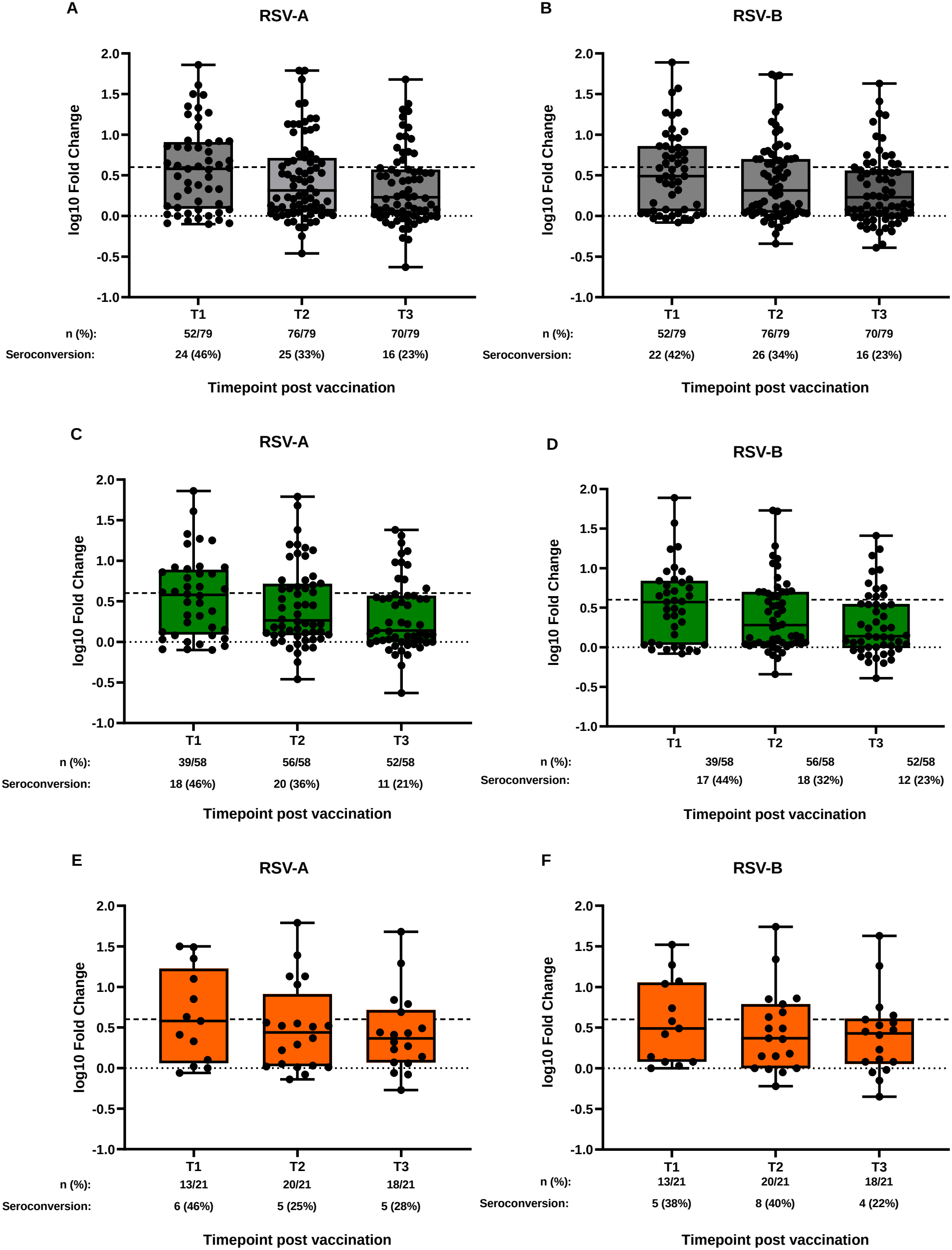
Fold change in RSV neutralizing antibody titers after prefusion F vaccination in lung transplant recipients. Neutralizing titers at 1 (T1), 6 (T2) and 12 (T3) months after vaccination are expressed as the log_10_ fold change relative to the pre-vaccination sample. (A, B) Whole cohort, (C, D) recipients of the adjuvanted RSVPreF3-AS01E vaccine, (E, F) recipients of the bivalent RSVpreF vaccine. Left panels (A, C, E) show responses to RSV subtype A, right panels (B, D, F) to RSV subtype B. Boxes denote the median and interquartile range, whiskers the full range; each dot represents one patient. The dotted line marks no change from baseline (fold change = 1), the dashed line marks a 4-fold rise. Below each timepoint, n (%) indicates the number of patients sampled relative to the cohort, and “Seroconversion” the proportion achieving a ≥4-fold rise.

**Figure 2:**
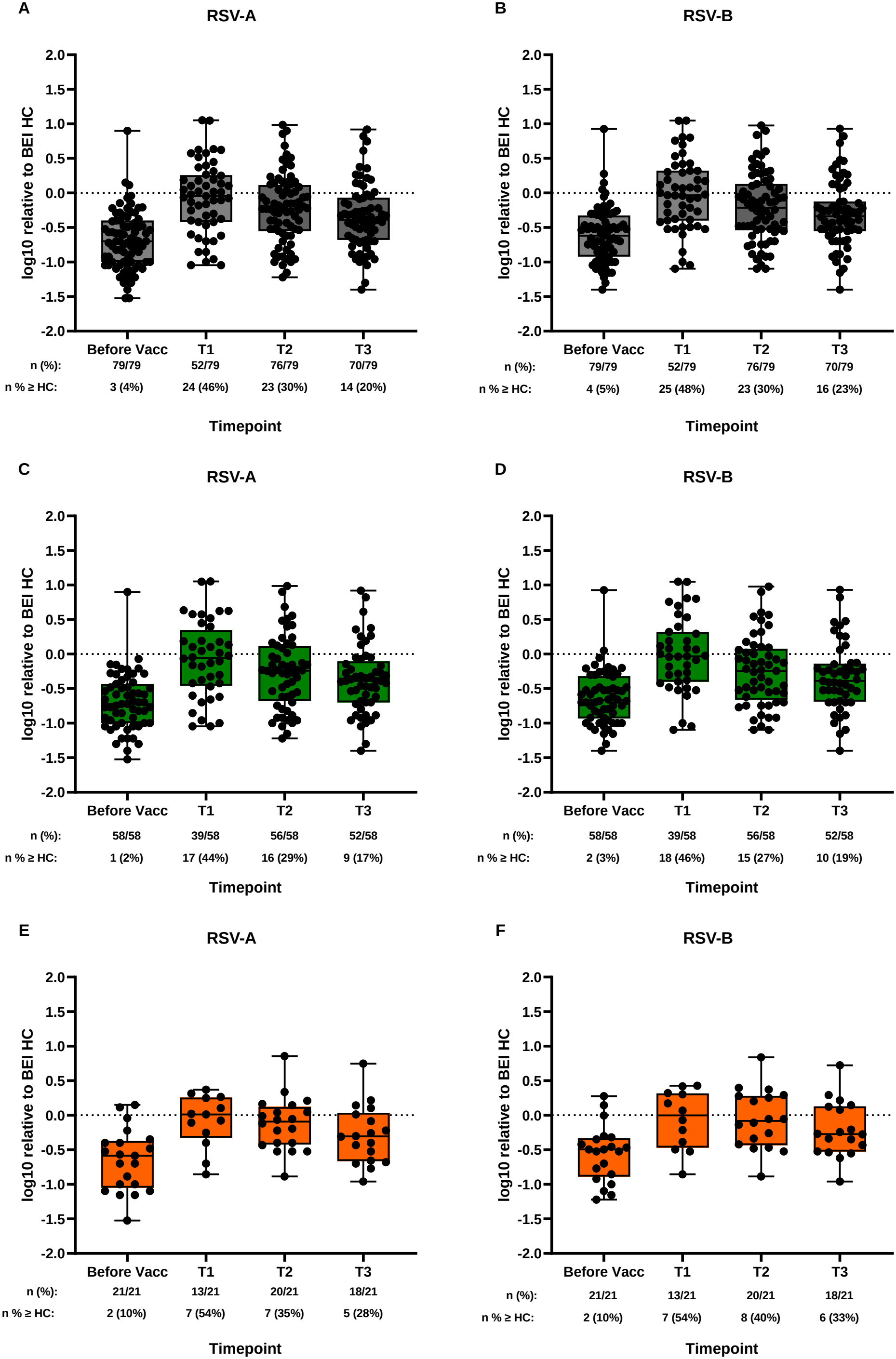
RSV neutralizing antibody titer relative to the BEI high-titer reference serum after prefusion F vaccination. Titers before vaccination and at 1 (T1), 6 (T2) and 12 (T3) months are expressed as the log_10_ ratio to the BEI Resources high-titer reference serum (HC), a value of 0 corresponds to titers equal to the reference. Panel and color assignments, box definitions and individual data points are as in Figure 1. Below each timepoint, n (%) indicates the number of patients sampled and “n % ≥ HC” the proportion with titers at or above the reference serum.

Denominators for all descriptive proportions correspond to the number of patients with an available sample at the respective timepoint. The geometric mean fold increase was calculated as the mean of the log_10_ fold changes, back transformed and with 95% confidence intervals derived on the log_10_ scale using a normal approximation. The exact (Clopper–Pearson) binomial method was used to calculate confidence intervals for seroconversion proportions. These intervals describe the precision of the estimate at each timepoint and were not used to compare timepoints, which was done in the mixed-effects models.

Because each patient contributed up to three post-vaccination measurements, factors associated with the antibody response were analyzed using linear mixed-effects models with the log_10_ fold change as the dependent variable and a random intercept per patient to account for the correlation between repeated measurements from the same individual (Table 2). Fixed effects were specified a priori and comprised timepoint, the pre-vaccination titer expressed as the log_10_ ratio to the high-titer reference serum, age, time since transplantation, estimated glomerular filtration rate, mycophenolate mofetil use, prior B-cell depleting therapy and vaccine type. The number of covariates was limited to eight in order to ensure that there were approximately ten patients per estimated between-patient parameter. Collinearity was low throughout (all variance inflation factors <1.3). Time since transplantation was log-transformed because of its right-skewed distribution. Separate models were fitted for RSV subtypes A and B. Because responses to the two subtypes were measured in the same patients, the two model columns are not statistically independent and were not formally compared.

**Table 2.** Factors associated with the fold change in RSV neutralizing antibody titers after prefusion F vaccination. Estimates are derived from linear mixed-effects models with a random intercept per patient, fitted separately for RSV subtypes A and B. Coefficients were back-transformed and are expressed as the multiplicative change in fold rise per unit increase of the covariate. Because responses to both subtypes were measured in the same patients, the two subtype columns are not statistically independent and were not formally compared.

|  | **RSV subtype A** |  | **RSV subtype B** |  |
| **Covariate** | **GMR (95% CI)** | ***P*** | **GMR (95% CI)** | ***P*** |
|---|---|---|---|---|
| **Timepoint after vaccination (reference: 1 month)** |  |  |  |  |
| 6 months | 0.76 (0.67–0.87) | **<0.001** | 0.76 (0.66–0.87) | **<0.001** |
| 12 months | 0.58 (0.51–0.67) | **<0.001** | 0.58 (0.50–0.66) | **<0.001** |
| **Patient factors** |  |  |  |  |
| Pre-vaccination titer, per 10-fold higher<sup>a</sup> | 0.30 (0.17–0.52) | **<0.001** | 0.36 (0.20–0.65) | **0.001** |
| Age, per 10 years | 1.25 (0.98–1.60) | 0.075 | 1.23 (0.98–1.56) | 0.084 |
| Time since transplantation, per 10-fold longer<sup>b</sup> | 2.07 (1.07–4.03) | **0.035** | 2.08 (1.11–3.93) | **0.026** |
| eGFR, per 10 mL/min/1.73 m<sup>2</sup> higher | 0.98 (0.88–1.09) | 0.73 | 0.98 (0.89–1.09) | 0.75 |
| **Immunosuppression at vaccination** |  |  |  |  |
| Mycophenolate mofetil (vs. none) | 0.91 (0.51–1.64) | 0.76 | 1.04 (0.59–1.83) | 0.90 |
| Prior B-cell depleting therapy (vs. none)<sup>c</sup> | 1.16 (0.58–2.32) | 0.67 | 1.05 (0.53–2.08) | 0.88 |
| **Vaccine product** |  |  |  |  |
| RSVpreF (vs. RSVPreF3-AS01E) | 1.32 (0.79–2.20) | 0.30 | 1.35 (0.82–2.22) | 0.24 |

<sup>a</sup> Pre-vaccination neutralizing titer expressed relative to the BEI Resources high-titer reference serum.
<sup>b</sup> Time since first transplantation, log<sub>10</sub>-transformed because of its right-skewed distribution.
<sup>c</sup> Exposure was limited to 10 patients; the confidence interval is correspondingly wide.
Random intercept SD 0.420 (RSV-A) and 0.402 (RSV-B); residual SD 0.158 and 0.157; intraclass correlation coefficient 0.88 and 0.87.
*Abbreviations: GMR, geometric mean ratio;* CI, confidence interval; eGFR, estimated glomerular filtration rate; RSV, respiratory syncytial virus; SD, standard deviation

Mixed-effects models use all available observations under a missing-at-random assumption, allowing patients with incomplete sampling to be retained without imputation. Coefficients were back-transformed and are reported as the multiplicative change in fold rise with 95% confidence intervals. Comparison between the two vaccine products was pre-specified as an exploratory secondary analysis and assessed by the vaccine main effect in the same models. Given the smaller number of RSVpreF recipients, these estimates should be regarded as hypothesis-generating. Because vaccine allocation was not randomized, no statistical tests were performed between baseline characteristics (Supplementary Table S1).

Analyses were performed in R version 4.5.0 using the lme4 and lmerTest packages; p values were derived from Satterthwaite approximations for degrees of freedom. Two-sided p values below 0.05 were considered statistically significant.

## Results

### Patient characteristics

Seventy-nine lung transplant recipients were included (Table 1). Median age at vaccination was 57.4 years (IQR 51.3–63.1), 34 patients (43%) were female, and the median time since transplantation was 5.8 years (IQR 2.6–11.1). At vaccination, 71 patients (90%) received tacrolimus and 8 (10%) ciclosporin, 61 (77%) received mycophenolate mofetil (median daily dose 1500 mg, IQR 1000–2000), 11 (14%) everolimus and 4 (5%) azathioprine. Prednisolone was given to 78 patients (99%) and 75 (95%) were on triple immunosuppression. Ten patients (13%) had previously received B-cell depleting therapy, and 22 (28%) had a documented RSV infection before vaccination. Fifty-eight patients (72%) received the adjuvanted RSVPreF3-AS01E vaccine and 21 (28%) the bivalent unadjuvanted RSVpreF vaccine. Baseline characteristics by vaccine and by transplant indication are shown in Supplementary Tables S1 and S2.

### Fold change in neutralizing antibody titers

Geometric mean fold rise against RSV-A was 3.80 (95% CI 2.75–5.26) at 1 month, 2.85 (2.20–3.69) at 6 months and 2.23 (1.74–2.86) at 12 months. Values for RSV-B were 3.55 (2.62–4.80), 2.66 (2.09–3.39) and 2.11 (1.67–2.67) (Figure 1A, B). Seroconversion against RSV-A was observed in 24 of 52 recipients at 1 month (46%, 95% CI 32–61), in 25 of 76 at 6 months (33%, 23–45) and in 16 of 70 at 12 months post vaccination (23%, 14–34). For RSV-B the corresponding proportions were 22 of 52 (42%, 29–57), 26 of 76 (34%, 24–46) and 16 of 70 (23%, 14–34). Proportions by vaccine product are shown in Figure 1C–F. For RSVPreF3-AS01E, seroconversion against RSV-A was observed in 46% (30–63) at 1 month, 36% (23– 50) at 6 months and 21% (11–35) at 12 months. For RSVpreF the proportions were 46% (19–75), 25% (9–49) and 28% (10–53). Against RSV-B, proportions were 44% (28–60), 32% (20–46) and 23% (13–37) for RSVPreF3-AS01E and 38% (14–68), 40% (19–64) and 22% (6–48) for RSVpreF.

### Titers relative to the reference serum

Before vaccination, only 3 out of 79 patients (4%) had titers at or above the BEI high-titer reference serum for RSV-A and 4 out of 79 (5%) had titers at or above the BEI high-titer reference serum for RSV-B. This increased to 24 out of 52 (46%) and 25 out of 52 (48%) after one month but then declined to 23 out of 76 (30%) for both subtypes after 6 months and to 14 out of 70 (20%) and 16 out of 70 (23%) after 12 months (Figure 2A, B). A similar pattern was observed for both vaccines, with 44–46% and 54% reaching the reference serum at 1 month and 17–19% and 28–33% at 12 months for the adjuvanted and bivalent vaccine, respectively (Figure 2C–F).

### Factors associated with the antibody response

Neutralizing responses declined significantly for both subtypes over the first year. Relative to 1 month, the geometric mean ratio was 0.76 (95% CI 0.67–0.87) at 6 months and 0.58 (0.51–0.67) at 12 months for RSV-A, with identical point estimates observed for RSV-B (Table 2). Of the patient factors examined, only time since transplantation was associated with the magnitude of the response, each 10-fold longer interval corresponded to a 2.07-fold higher response for RSV-A (1.07–4.03, p = 0.035) and a 2.08-fold for RSV-B (1.11–3.93, p = 0.026). A higher pre-vaccination titer was associated with a smaller fold rise, with a geometric mean ratio of 0.30 (0.17–0.52) for RSV-A and 0.36 (0.20–0.65) for RSV-B. Renal function, mycophenolate mofetil use and prior B-cell depleting therapy showed no association. Similarly, vaccine type was not associated with the response, with a geometric mean ratio of 1.32 for RSVpreF versus RSVPreF3-AS01E (0.79–2.20) for RSV-A and 1.35 (0.82–2.22) for RSV-B. Between-patient variation accounted for most of the total variance (intraclass correlation coefficient 0.88 for RSV-A and 0.87 for RSV-B), indicating that individual response magnitude was consistent across timepoints.

### Clinical events during follow-up

During the 12 months following vaccination, breakthrough RSV infection was documented in 2 of 79 recipients (3%). Neither recipient required hospitalization, and neither developed chronic lung allograft dysfunction within 90 days of infection. HLA antibody testing was performed as clinically indicated. De novo donor-specific antibodies were documented in 1 patient. Due to the small number of events and the lack of an unvaccinated comparator group, these observations are purely descriptive.

## Discussion

In this cohort of 79 lung transplant recipients, a single dose of a licensed RSV prefusion F vaccine elicited neutralizing antibody responses against both subtypes, with seroconversion in 46% of recipients at one month. Responses waned substantially over the following year. Time since transplantation was associated with response magnitude, and responses to RSV-A and RSV-B were closely concordant within patients. Both licensed protein-based products were assessed in the same assay, in routine care and without age restriction.

Since the licensure of RSV prefusion F vaccines, a few studies have examined humoral responses in solid organ transplant recipients, mostly in mixed cohorts comprising several organ types. In a Canadian interventional cohort, seroconversion defined by neutralizing antibodies occurred in 19 of 39 lung transplant recipients (48.7%) four to six weeks after vaccination, with a 3.0-fold rise in neutralizing titers, matching our results [19]. A cohort of 30 lung transplant recipients aged 60 years or older reported an antibody response in 40% two months after a single dose, while all vaccinees mounted a CD4^+^ T cell response [20], although that rate was based on binding antibodies without information on neutralizing capacity. In 38 immunocompromised adults, predominantly renal transplant recipients, seroconversion defined as a ≥4-fold rise in prefusion F IgG occurred in 61% and less than 50% in allogeneic hematopoietic stem cell transplant recipients [8, 21]. Comparison across studies is limited by differences in how the response was measured. Several cohorts of lung transplant, other solid organ transplant and stem cell transplant recipients report absolute antibody concentrations before and after vaccination without measuring neutralizing capacity and without defining seroconversion. Their results therefore describe the size of the increase and not the proportion of patients reaching a defined threshold [7, 22-24]. Where seroconversion is defined the underlying assays differ precluding direct numerical comparison. However, a measurable humoral response to RSV prefusion F vaccination is consistently demonstrable, albeit attenuated relative to immunocompetent adults [25].

Follow-up in transplant recipients has recently been extended to 12 months in two studies [10, 14]. In the Canadian cohort cited above [19], seroconversion by neutralizing antibodies declined from 47% at 6 months to 24% at 12 months, with titers falling to 1.65-fold above baseline [14]. The 12-month proportion is nearly identical to ours (23%), whereas the 6-month rate was higher (47% versus 33%). A phase 2b randomized trial compared one with two doses of the adjuvanted vaccine in 261 kidney or lung transplant recipients, 75 of them lung recipients, with a non-immunocompromised control group followed for 12 months [10]. One month after a single dose, titers in transplant recipients remained below those of the controls, with adjusted geometric mean titer ratios of 1.63 for RSV-A and 1.69 for RSV-B. A second dose raised titers by a factor of 1.34 and 1.26 and brought them into the range of the controls (ratios 1.02 and 1.01). At 12 months titers were still above baseline in all groups, and 27.8 percent of single-dose recipients met the fourfold criterion for RSV-A, close to the 23 percent we observed. In immunocompetent adults, previous studies have demonstrated a decline in neutralizing antibody responses over 12 months, while substantial proportions of participants continued to meet predefined seroconversion criteria throughout follow-up [10, 26-28].

In our cohort, a higher pre-vaccination titer was associated with a smaller fold rise and a longer interval since transplantation with a larger one. Interestingly, mycophenolate mofetil, prior B-cell depleting therapy, renal function, age and vaccine product showed no association. Among allogeneic hematopoietic stem cell transplant recipients, seroconversion occurred in 75% of those vaccinated more than one year after transplantation but in only 9% of those vaccinated within the first year and lower baseline titers were associated with a shorter interval since transplantation. A second cohort of allogeneic transplant recipients showed the same pattern, with seroconversion rates increasing as the interval since transplantation lengthened [21, 29]. The effect of time since transplantation has been reported in three further cohorts for neutralizing antibodies, anti-RSV-F IgG and pan-RSV IgG [7, 19, 20]. However, not all cohorts have found such an association, and the discrepancy is difficult to resolve because the definition of exposure and outcome differ across studies [8, 22, 23]. Our estimate comes from a model that uses all available measurements and accounts for each patient’s pre-vaccination titer, and it is consistent with the stepwise reduction of immunosuppressive intensity over time and with associations reported for other vaccines in transplant recipients. Similarly, the data on mycophenolate mofetil are inconsistent. Reduced responses to mycophenolate have been reported [7, 10, 23] and it is also one of the most reliable negative predictors of seroconversion in the SARS-CoV-2 vaccine literature for transplant recipients [30]. Our data suggest that its effect on the response to the RSV vaccine is modest compared to the cumulative impact of immunosuppression, as measured by time since transplantation.

We expressed our results as neutralizing titers relative to the high-titer reference serum by BEI Resources to place them on a scale that can be interpreted beyond our own assay. Using the same reference-based definition, 22 out of 38 immunocompromised adults (58%) achieved high-titer neutralization four weeks after vaccination, which is a close match for the 46–48% observed at one month [31]. However, the scale has no clinical significance, as there is no established correlate of protection for RSV. Studies linking antibody levels to clinical outcomes are required to establish what titer confers protection in transplant recipients. It is notable that clinical protection appears to persist despite attenuated humoral responses. In a test-negative case-control study of 787,822 adults aged 60 years or older who have been tested, the effectiveness of the vaccine against RSV-associated medically attended illness was found to be 70.4% among immunocompromised patients [32].

The strengths of this study include its size and the fact that it included both licensed products at a single center. The follow-up period was extended to 12 months and was almost complete at 6 and 12 months, which addressed durability across a full RSV season. Neutralization was quantified as the half-maximal inhibitory serum dilution from the full four-parameter curve, which uses the entire titration instead of a single threshold dilution. No age restriction was applied, so younger recipients are represented.

Limitations include the single-center design and the absence of a randomized or unvaccinated comparator group. Vaccine allocation reflected availability and prescriber preference. Therefore, the comparison between products was pre-specified as exploratory and was not designed to exclude clinically significant differences. Post-vaccination sampling was incomplete, particularly at one month, because patients who were vaccinated shortly after licensure could only be enrolled after study initiation. As sample availability was determined by administrative and logistical factors rather than the antibody response, these data can be considered missing at random. Mixed-effects models were used for all observations without imputation. Associations with infrequent exposures, notably prior B-cell depleting therapy in ten patients, have wide confidence intervals and should not be interpreted as evidence of absence.

## Conclusion

RSV prefusion F vaccination elicited neutralizing responses against both subtypes in a substantial proportion of lung transplant recipients. However, these responses waned markedly, with only about a fifth maintaining titers at or above the reference serum at 12 months. As there is no established correlate of protection, the clinical implications of this decline remain uncertain. These findings provide a rationale for prospective studies of additional-dose strategies but do not define an appropriate interval for revaccination.

## Supporting information

Supplement material, suppkement table S1 and S2

## Acknowledgements

We thank the patients who agreed to provide samples for this study. We thank Marie-Anne Rameix-Welti (Institut Pasteur, Paris, France) and W. Paul Duprex (University of Pittsburgh, USA) for providing the recombinant GFP-expressing RSV-A and RSV-B strains, respectively.

The following reagents were obtained through BEI Resources, NIAID, NIH: Human Reference Antiserum to Respiratory Syncytial Virus, NR-4020; Human Antiserum to Respiratory Syncytial Virus, High Control, NR-4021; Human Antiserum to Respiratory Syncytial Virus, Medium Control, NR-4022; Human Antiserum to Respiratory Syncytial Virus, Low Control, NR-4023. Human serum IgG depleted control, NR-49447.

## CRediT authorship contribution statement

Christopher Alexander Hinze: Conceptualization, Methodology, Formal analysis, Investigation, Data curation, Visualization, Writing – original draft. Ole Zelmer: Conceptualization, Investigation, Writing – review & editing. Charlotte Sybrecht: Investigation, Writing – review & editing. Sibylle Haid: Methodology, Supervision, Writing – review & editing. Jens Gottlieb: Conceptualization, Resources, Supervision, Writing – review & editing. Thomas Pietschmann: Conceptualization, Methodology, Resources, Supervision, Funding acquisition, Writing – review & editing.

## Ethics approval and consent to participate

The study was approved by the Ethics Committee of Hannover Medical School (approval number 11328_BO_K_2024) and was conducted in accordance with the Declaration of Helsinki. All participants provided written informed consent before sample collection.

## Data availability

The data that support the findings of this study are not publicly available because they contain information that could compromise the privacy of the participants. Individual neutralization titers and the corresponding clinical data are available from the corresponding author on reasonable request.

## Declaration of generative AI and AI-assisted technologies in the writing process

During the preparation of this work the authors used Claude (Anthropic) to assist with language editing and with writing and checking the R code used for the statistical analysis. All analyses were run and verified by the authors, who reviewed and edited the content as needed and take full responsibility for the content of the publication.

