## Supplement material, suppkement table S1 and S2 for "Humoral response and one-year durability of RSV prefusion F vaccination in lung transplant recipients"

### Supplementary Methods

#### Serum samples

Blood was collected into serum tubes and centrifuged at 1000 rpm for 10 minutes. Serum was aliquoted and stored at −80 °C. Aliquots were thawed once for analysis, so that samples were not subjected to repeated freeze–thaw cycles.

#### Cells and viruses

HEp-2 cells (ATCC-CCL-23) were maintained in Advanced MEM (Gibco, Thermo Fisher, USA) supplemented with 10% FCS, 100 U/ml penicillin, 100 µg/ml streptomycin, 2 mM L-glutamine, 1% non-essential amino acids, were confirmed free of mycoplasma contamination, and were used between passages 10 and 20 to ensure consistent susceptibility to infection. The ability to neutralize the recombinant GFP-expressing viruses rHRSV-A-GFP [16] and $rHRSV^{B05}EGFP$ [17] was assessed.

#### Assay procedure

Cells were seeded at $3 \times 10^4$ cells per well in 96-well plates and incubated overnight at 37 °C in a humidified 5% $CO_2$ atmosphere. Serum samples were heat-inactivated at 56 °C for 30 minutes to eliminate complement activity and serially diluted fourfold in MEM from 1:10 to 1:40,960. Each dilution was mixed with an equal volume of virus stock at a multiplicity of infection of 0.5 and incubated for 1 hour at 37 °C, after which 100 µL of the serum–virus mixture was transferred onto the cell monolayers in technical triplicates and incubated for a further 24 hours. The medium was then aspirated, cells were washed once with 100 µL phosphate-buffered saline per well and detached with 40 µL of 0.25% trypsin-EDTA for 5–10 minutes at 37 °C; detachment was confirmed by light microscopy and cells were resuspended by pipetting. After addition of 100 µL MEM, the entire volume was transferred to a 96-well V-bottom plate and centrifuged at 500 × g for 5 minutes at room temperature. The supernatant was discarded, cells were fixed in 100 µL of 3% paraformaldehyde and resuspended by repeated pipetting. Acquisition was performed on a Sony SA3800 spectral cell analyzer using SA3800 software (version 2.1.0.06140), recording 5,000 events per well, and data were analyzed with FlowJo (version 10.10.0, BD Biosciences).

#### Controls

Each plate included cell-only and serum-free, virus-inoculated control together with the BEI Resources reference sera NR-4020 (Human Reference Antiserum to RSV), NR-4021 (High Control), NR-4022 (Medium Control) and NR-4023 (Low Control), reconstituted and used according to the supplier’s instructions. During assay establishment, human IgG-depleted serum (NR-49447) abolished neutralizing activity, confirming that the measured activity was antibody-mediated.

#### Quantification

Background fluorescence determined from the cell-only control was subtracted, and the proportion of GFP-positive cells was then normalized to the virus-only control of the same plate, defining 0% and 100% neutralization. Half-maximal inhibitory serum dilutions (IC50) were derived by four-parameter logistic regression with top and bottom constrained to 100% and 0% using GraphPad Prism (version 11.0.0, GraphPad Software, San Diego, CA) and are expressed as the reciprocal serum dilution. Curves with a coefficient of determination below 0.95 were repeated, and all reported titers fell within the measurable range of the assay.

### Supplementary Tables

#### Table S1. Baseline characteristics by vaccine received

Values are median (interquartile range) or n (%).

| Characteristic | RSVPreF3-AS01E<br>(n = 58) | RSVpreF<br>(n = 21) |
| --- | --- | --- |
| **Demographics** | | |
| Age at vaccination, years | 58.8 (52.4–63.6) | 55.9 (48.4–60.4) |
| Female sex | 23 (40) | 11 (52) |
| Body mass index, $kg/m^2$ | 23.4 (21.0–25.5) | 22.4 (20.5–24.2) |
| **Transplant characteristics** | | |
| Bilateral lung transplantation | 58 (100) | 20 (95) |
| Re-transplantation | 5 (9) | 4 (18) |
| Time since transplantation, years[a] | 5.8 (2.3–11.0) | 7.1 (3.7–11.2) |
| **Indication for transplantation** | | |
| Interstitial lung disease | 20 (35) | 6 (27) |
| COPD / emphysema | 15 (26) | 7 (32) |
| of which α1-antitrypsin deficiency | 5 (9) | 3 (14) |
| Cystic fibrosis | 14 (25) | 6 (27) |
| Non-CF bronchiectasis | 4 (7) | 1 (5) |
| Sarcoidosis | 2 (4) | 2 (9) |
| Other[b] | 2 (4) | 0 (0) |
| **Immunosuppression at vaccination** | | |
| Tacrolimus | 52 (91) | 19 (86) |
| Trough level, µg/L | 7.6 (5.8–9.3) | 7.0 (6.5–9.2) |

| **Characteristic** | **RSVPreF3-AS01E (n = 58)** | **RSVpreF (n = 21)** |
| --- | --- | --- |
| Ciclosporin | 5 (9) | 3 (14) |
| Trough level, µg/L | 60.0 (51.0–78.0) | 63.0 (56.5–63.5) |
| Mycophenolate mofetil | 43 (75) | 18 (82) |
| Daily dose, mg | 1500 (1220–2000) | 1500 (790–2000) |
| Everolimus | 8 (14) | 3 (14) |
| Azathioprine | 3 (5) | 1 (5) |
| No antimetabolite or mTOR inhibitor | 3 (5) | 0 (0) |
| Prednisolone | 56 (98) | 22 (100) |
| Triple immunosuppression | 53 (93) | 22 (100) |
| Prior B-cell depleting therapy | 6 (11) | 4 (18) |
| **Renal function** | | |
| eGFR, mL/min/1.73 $m^2$[c] | 60.2 (43.3–71.7) | 50.7 (40.4–74.0) |
| eGFR <60 (CKD stage ≥G3) | 28 (49) | 14 (64) |
| eGFR <30 (CKD stage ≥G4) | 5 (9) | 4 (18) |
| **RSV history** | | |
| Documented RSV infection before vaccination[d] | 17 (30) | 5 (23) |

[a] Calculated from the first transplantation.

[b] Eisenmenger syndrome (n = 1) and combined heart–lung and liver transplantation for restrictive cardiomyopathy (n = 1).

[c] CKD-EPI 2021 (race-free) creatinine equation.

[d] Any PCR-confirmed RSV infection documented in the institutional record prior to vaccination.

Abbreviations: CKD, chronic kidney disease; eGFR, estimated glomerular filtration rate; RSV, respiratory syncytial virus.

**Table S2. Baseline characteristics by indication for transplantation**

Values are median (interquartile range) or n (%). The six-category classification used in Table 1 was collapsed into three biologically defined groups for subgroup analyses; the residual "Other" category (n = 2) is shown for completeness but was not analyzed separately.

| Characteristic | Fibrotic / interstitial (incl. sarcoidosis) | Obstructive (COPD / emphysema) | CF + bronchiectasis | Other[b] |
| --- | --- | --- | --- | --- |
| **n** | **30** | **22** | **25** | **2** |
| **Demographics** | | | | |
| Age at vaccination, years | 58.6 (54.5–64.1) | 61.1 (58.5–63.5) | 48.9 (40.2–55.3) | 56.5 (56.2–56.8) |
| Female sex | 11 (37) | 10 (45) | 12 (48) | 1 (50) |
| Body mass index, $kg/m^2$ | 23.8 (20.3–27.8) | 23.3 (21.2–24.8) | 22.6 (20.2–23.6) | 28.6 (26.1–31.1) |
| **Transplant characteristics** | | | | |
| Time since transplantation, years[a] | 4.2 (1.8–8.7) | 4.1 (1.5–9.0) | 10.2 (7.4–17.0) | 24.9 (22.5–27.2) |
| Re-transplantation | 3 (10) | 0 (0) | 6 (24) | 0 (0) |
| **Immunosuppression** | | | | |
| Tacrolimus | 28 (93) | 20 (91) | 21 (84) | 2 (100) |
| Mycophenolate mofetil | 27 (90) | 16 (73) | 17 (68) | 1 (50) |
| Everolimus | 2 (7) | 6 (27) | 2 (8) | 1 (50) |
| Triple immunosuppression | 30 (100) | 22 (100) | 21 (84) | 2 (100) |
| Prior B-cell depleting therapy | 2 (7) | 3 (14) | 4 (16) | 1 (50) |
| **Renal function** | | | | |
| eGFR, mL/min/1.73 $m^2$ [c] | 55.1 (42.4– | 61.8 (46.8– | 48.8 (33.5– | 53.5 (49.1– |

| **Characteristic** | **Fibrotic / interstitial (incl. sarcoidosis)** | **Obstructive (COPD / emphysema)** | **CF + bronchiectasis** | **Other[b]** |
| --- | --- | --- | --- | --- |
| | 70.4) | 77.4) | 74.2) | 58.0) |
| eGFR <60 (CKD stage ≥G3) | 16 (53) | 10 (45) | 15 (60) | 1 (50) |
| **RSV history and vaccine received** | | | | |
| Documented RSV infection before vaccination[d] | 7 (23) | 2 (9) | 12 (48) | 1 (50) |
| RSVPreF3-AS01E (adjuvanted) | 22 (73) | 16 (73) | 18 (72) | 2 (100) |
| RSVpreF (bivalent, non-adjuvanted) | 8 (27) | 6 (27) | 7 (28) | 0 (0) |

[a] Calculated from the first transplantation.

[b] Eisenmenger syndrome (n = 1) and combined heart–lung and liver transplantation for restrictive cardiomyopathy (n = 1).

[c] CKD-EPI 2021 (race-free) creatinine equation.

[d] Any PCR-confirmed RSV infection documented in the institutional record prior to vaccination.

Abbreviations: CKD, chronic kidney disease; eGFR, estimated glomerular filtration rate; RSV, respiratory syncytial virus.
